# An Evolutionary Algorithm for the Discovery and Refinement of Gene Regulatory Networks

**DOI:** 10.64898/2026.12.13.773678

**Authors:** Krishay Singh, Herbert Sauro

## Abstract

Gene regulatory networks (GRNs) are capable of illustrating the specific regulatory interactions between genes, which help showcase how certain genes work together to output specific functions in differentiated cells. Being able to produce such gene regulatory networks, based on time-series expression data, therefore remains a priority in systems biology. To address this, we developed a two-stage evolutionary algorithm. First, the algorithm produces random GRNs and searches through kinetic parameters and logic gate-based rate laws to evolve towards a given protein concentration time series. The second stage then refines successful networks separately, chosen to allow for a diverse set of successful GRNs. It does so by penalizing the fitness function in terms of network size. We tested seven sets of logic gates - single-gated activation, single-gated inhibition, OR, AND, NOR, NAND, XOR, and EQ - on an oscillator objective function. Single-input rate laws showed a 58.5% rate of making successful oscillators, compared to 20.5% when using all logic gates. For the refinement algorithm, the median edge count decreased by 33.3% when compared to the original network (n=291). Using Jacobian analysis, 92% of models were sustained oscillators (n=150). The search also showcases a near threefold increase in speed as CPU workers approached 6 cores. These results show that regulatory functions during search affect network curation, and refinement can reduce network size notably while remaining the prescribed trajectory.

## 1. Introduction

### 1.1. Gene Regulatory Networks as Dynamical Systems

Gene regulatory networks (GRNs) are integral to the regulation of gene expression, and describe how and when genes are transcribed and synthesized into their corresponding proteins. They showcase the array of genes that work together to output a specific function, and highlight the regulatory connections that make this possible. Through these networks, cells undergo a variety of functions, such as differentiation, environmental adaptation, and growth. These processes depend on the precise interactions between regulatory molecules, specifically transcription factors. Disruptions to these regulatory interactions can alter cellular function and cause pathological conditions. As such, understanding GRNs is therefore necessary for uncovering the molecular mechanisms that govern the relationship between protein species.

GRNs can be represented as an interconnected network in which genes participate in regulatory interactions to produce target protein species. Regulatory molecules influence the expression of target genes by activating or repressing transcription. These effects are mediated by interactions with DNA sequences such as the promoter and enhancer regions, ultimately influencing the production of the target protein. Meanwhile, protein degradation regulates the abundance of the protein, ensuring that gene expression is controlled dynamically. Consequently, the behavior of a GRN depends both on its regulatory framework as well as the kinetic parameters that govern the synthesis and degradation reactions. Figure 1 shows an example of a representation of a GRN. Sub-figure -1a showcasing the mechanisms of protein synthesis; degradation; regulatory regions; and interaction, while sub-figure -1b showcases the GRN in a simpler manner, showcasing genes and the regulatory interactions.

**Figure 1:**
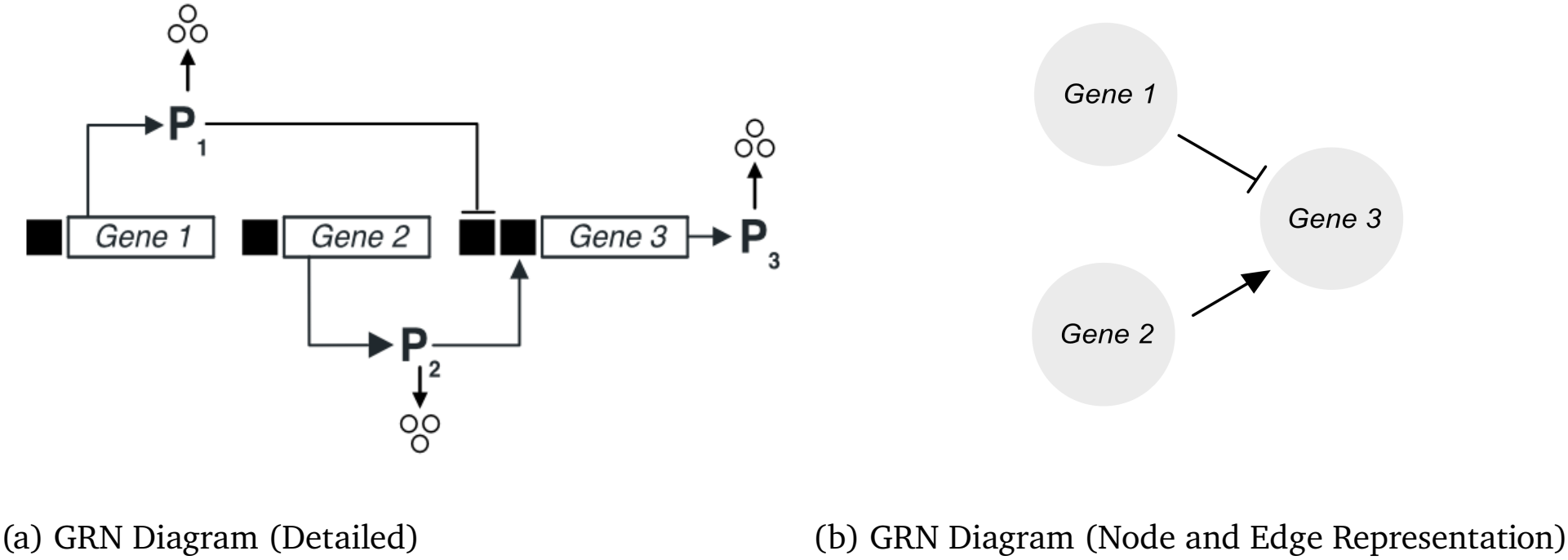
This is an example of a three-gene GRN, showcasing an intricate, biological representation, and a simpler, network representation. In (a), P_1_, the protein series expressed by Gene 1, represses gene 3 (as seen by the blunt-end arrowhead) and P_2_, expressed by Gene 2, activates Gene 3 (as seen by the pointed arrowhead). Gene 3 then produces P_3_. For the synthesis of each protein, degradation occurs, as illustrated by the three circles above/below the protein species. The dark boxes represent the regulatory regions; Gene 3 appears to have 2 since it has a regulatory connection with both Gene 1 and 2. Two representations of the same three-gene regulatory network. In (b), the circles are nodes, which represent the genes. They encompass the process of protein synthesis of degradation seen in (a). The arrowheads, blunt and pointed, represent repressors and activators respectively. The gene that they point to, which is Gene 3, is said to be the target gene, and encompasses the regulatory regions (which are not explicitly shown). This representation will be used henceforth for experiments and analyses conducted in this paper.

GRNs can form feedback loops, where the expression of one gene can influence the activity of other genes in the same network. These interactions can produce complex dynamical behaviors, including oscillations, bistability, and sustained gene expression changes. Even small changes in the regulatory architecture can substantially change these behaviors over a time period, showcasing how dynamic GRNs are.

However, identifying the underlying architecture responsible for particular biological behavior remains challenging, as multiple distinct networks can produce similar arrays of protein species. As such, it is important to be able to generate and study collections of these networks to identify motifs that cause specific behaviors.

### 1.2. Research Gaps

Early work on GRNs grew out of early work on the interdependent nature of genes, and how they control the expression of other genes. Jacob and Monod (1961) were among the first to provide an explanation for the relationship of genes, claiming that the regulator and operator genes controlled the rate of synthesis through repressors ^8^. After understanding the relationships present within GRNs, mathematical models made it possible to understand how such interactions gave rise to distinct behaviors ^10,14^. Many studies, like Goodwin (1965), have since then showcased how dynamics and feedback loops in these GRNs can give rise to certain objective functions, such as oscillators ^7^. Gardner et al. (2000) further showcased that small synthetic gene circuits could produce bistable switches and oscillators ^5^.

Research in the discovery of such computational networks has also progressed substantially, from demonstrating the viability of evolutionary search for generating biochemical circuits ^1^ to investigating how these circuits can be discovered efficiently and simplified.

Early studies established how searching over network structure and several kinetic parameters could produce diverse behaviors, namely oscillations, bistable switches, homeostasis, and signal processing ^12,3^. Subsequent work has addressed additional challenges, such as the removal of excess connections and the preservation of population diversity.^4^

These advances make the representation of regulatory interactions an important consideration for experimental setups. A network’s behavior depends not only on the equations that govern a singular gene, but also the regulatory connections and mathematical functions through which regulators influence the synthesis of target protein species. Different rate laws for combining two regulators can produce drastically different responses even if the network structure is otherwise the same. Furthermore, the regulatory mechanisms available to a search algorithm for networks may influence which architectures it discovers, the motifs around it, and the readiness of the model in satisfying the desired objective function.

The relationship between regulatory logic and network simplification remains insufficiently characterized in studies thus far. Network simplification refers to the reduction of regulatory interactions while preserving the same output objective function. This helps make it easier to understand the motifs that cause certain patterns in gene expression time series data.

Currently, Garcia-Bernardo and Eppstein (2015) demonstrated that evolutionary search combined with excessive pruning could reduce excess regulatory connections, but their model used a fixed mathematical rule for regulatory inputs synonymous with the OR logic gate rate law. Beyond their method, however, Garcia-Bernardo and Eppstein have identified that many others fail to even reach a simpler version of their network, namely Drennan and Beer (2006) ^2^; François and Hakim (2004) ^3^; Noman et al. (2013b) ^11^; van Dorp et al.(2013a,b)^15,16^. Those who attempted to minimize the complexity of the networks, such as Drennan and Beer (2006) ^2^ and van Dorp et al. (2013a) ^15^, saw increasing number of interactions instead of decreasing. ^4^

Similarly, Paladugu et al. explored several kinetic parameter searches, while Tatka et al. investigated the effects of evolutionary operators, like crossover, in mass-action reaction networks ^12,13^. These studies leave open how certain two-input regulatory rate laws affects network discovery under otherwise consistent search conditions.

Simplification methods hinge on the reduction of regulatory connections between protein species, as limiting those decreases the overall size of the network. Yet, existing simplification approaches lack the consideration of regulatory logic in the mathematical functions that dictate such simplification. For example, Garcia-Bernardo and Eppstein reduced regulatory connections through a penalty on Hill coefficient magnitudes, while Jørgensen et al. used sparsity-inducing priors to identify simpler models consistent with observations ^4,9^. These likewise do not resolve how regulatory logic influenced the number of protein species and regulatory connections required for specific objective functions.

Furthermore, computational approaches to GRN discovery may help uncover regulatory relationships from biological datasets that lack experimental metadata, providing insight into uncharacterized interactions between genes and their roles in the cell. Time-series gene expression data are particularly valuable since they show when genes respond, how long it persists for, and the patterns it follows. These patterns are therefore crucial for reverse-engineering candidate GRNs that yield similar expression levels. Fitting candidate networks to these trajectories are important since they can uncover regulatory interactions between genes that, on a larger scale, can help explain certain trends phenotypically.^11^.

Together, these limitations showcase how the current field of research lacks the inclusion of two-input regulatory rate laws in the evolution of gene regulatory networks, their simplification, and the ability to reverse-engineer GRNs given time-series expression data.

### 1.3. Contributions

This study presents an evolutionary framework for discovering gene regulatory networks whose protein-concentration trajectories over time reproduce specific objective functions and behaviors. By focusing on the limited scope of these objective functions, this study serves as the foundation for future applications of engineering GRNs based on time-series expression data.

This study focuses specifically on two-input regulatory rate laws, and incorporate them across the search model. The framework was evaluated using oscillators, step-down switches, and short-term dips. The principal contributions of this work includes the following:

- An evolutionary search capable of discovering multiple network motifs that reproduce objective functions.
- A refinement search that perturbs the network until unnecessary regulatory connections are removed such that the behavior still aligns with the objective function to enhance interpretability of such networks.
- An algorithm that incorporates a variety of logic gate rate laws to improve the understanding of regulatory connections in gene regulatory networks.
- A multiprocessing implementation that parallelizes network simulation and fitness evaluation to improve computational performance.
- An open-source and reproducible command-line interface (CLI) that records experimental configuration and random seeds to run the evolutionary algorithm, including the automatic generation of network diagrams, protein-concentration trajectories, Antimony models, and JSON files with metadata for the run.

## 2. Methods

### 2.1. Gene Regulatory Network Model

#### Network Representation

Each gene regulatory network was represented using protein species and their corresponding genes; each protein also had a first-order degradation step to ensure the networks were stable. Proteins had the capacity to regulate other genes. Each protein encoded a regulatory interaction between one target gene, and, depending on the randomly selected rate law, one or two regulator genes. Self-regulation was excluded.

Networks were randomly initialized with between 3–15 genes and 4–12 regulatory connections. Each target gene was limited to two regulatory input slots. Single-input interactions occupied one slot, whereas gated two-input interactions occupied both slots.

Networks were encoded as nested Python dictionaries containing the protein list, regulatory connections, degradation rates, and initial protein concentrations. Each gene was stored as a dictionary specifying the rate law, regulator or regulators, target protein, and parameters associated with the regulatory function.

#### Regulatory Functions

Regulatory interactions between genes in the network were modeled using Hill-type rate laws. We included both single-input and gated two-input laws.

In Table 1, *v* represents the synthesis rate of the given protein, while *A* and *B* denote regulator proteins. For all function types, *V*_*f*_ is a maximal rate of protein synthesis.

**Table 1:** Regulatory functions used to calculate gene-production contributions.

| **Gate** | **Regulatory equation** |
|---|---|
| Activation | $v = V_f \frac{A^h}{K_s + A^h}$ |
| Inhibition | $v = \frac{V_f}{K_s + A^h}$ |
| AND | $v = V_f \frac{K_1 K_2 A^{h_1} B^{h_2}}{1 + K_1 A^{h_1} + K_2 B^{h_2} + K_1 K_2 A^{h_1} B^{h_2}}$ |
| OR | $v = V_f \frac{K_1 A^{h_1} + K_2 B^{h_2}}{1 + K_1 A^{h_1} + K_2 B^{h_2}}$ |
| NOR | $v = \frac{V_f}{1 + K_1 A^{h_1} + K_2 B^{h_2} + K_3 A^{h_1} B^{h_2}}$ |
| NAND | $v = V_f \frac{1 + K_1 A^{h_1} + K_2 B^{h_2}}{1 + K_1 A^{h_1} + K_2 B^{h_2} + K_3 A^{h_1} B^{h_2}}$ |
| XOR | $v = V_f \frac{K_1 A^{h_1} + K_2 B^{h_2}}{1 + K_1 A^{h_1} + K_2 B^{h_2} + K_3 A^{h_1} B^{h_2}}$ |
| EQ | $v = V_f \frac{1 + K_1 A^{h_1} B^{h_2}}{1 + K_1 A^{h_1} + K_2 B^{h_2} + K_3 A^{h_1} B^{h_2}}$ |

**Table 2:** This table shows the oscillator success rate and its associated percentages, calculated by dividing the total number of successes by the number of trials (100 per batch).

| Regulatory Condition (Logic Gate) | Successful Networks | Success (%) |
|---|---|---|
| All gates available | 41 | 20.5% |
| Exclude AND | 42 | 21.0% |
| Exclude EQ | 57 | 28.5% |
| Exclude NOR | 43 | 21.5% |
| Exclude OR | 58 | 29.0% |
| Exclude XOR | 32 | 16.0% |
| Single-input only | 117 | 58.5% |
| Total | 390 | 27.9% |

Single-input interactions were represented as either activation or inhibition with regards to regulator *A*. The contribution from activation increased as the regulator protein’s concentration increased, while the contribution from inhibition increased as the concentration of the regulator protein decreased. Here, *K*_*s*_ represents the half-maximal response constants, while the Hill coefficient *h* controls response steepness.

To represent complex relationships analogous to true biological gating, we included two-input interactions that mimic logic gates. Each logic function received the concentrations of two regulator genes, *A* and *B*, where Hill coefficients *h*_1_ and *h*_2_ controlled the steepness of the responses to *A* and *B*, respectively. Additionally, *K*_1_ and *K*_2_, analogous to the function of *K*_*s*_ in the single-input equations, were weighted coefficients associated with their respective regulators. *K*_3_ was used when regulators *A* and *B* were multiplied together in NOR, NAND, XOR, and EQ logic gates, controlling how strong the joint presence of both regulators impacts *v*. All two-input interactions returned a single contribution to the synthesis rate of the target protein.

The complete set of regulatory functions is shown in Table 1.

#### Dynamic Modeling

The expression level of each gene depended on two terms; the synthesis rate and the degradation rate of the expressed protein. The synthesis rate consists of the contributions of all the regulatory interactions to the target gene, whereas the degradation rate is a simple first-order reaction rate.

To dynamically portray the instantaneous rate of change of the expression level, each gene was modeled using an ordinary differential equation with regulatory synthesis and degradation:

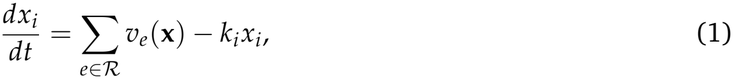

where *x*_*i*_ is the concentration of protein *i, ℛ* is the set of the total number of regulatory interactions targeting the gene, *v*_*e*_(**x**) is the synthesis contribution of interaction *e* for the applicable genes in the vector of genes **x**, and *k*_*i*_ is the degradation rate constant for the target gene.

Since the synthesis term may have multiple contributions, the term was calculated by summing the applicable regulatory functions described in Table 1. Genes without incoming interactions had a synthesis term of zero.

Initial gene-expression levels were uniformly and randomly selected from the range [0, 30], and degradation rates were randomly selected from [0.05, 1].

Furthermore, regulatory functions were sampled independently for each edge: *V*_*f*_ from [0, 1.0] and Hill coefficients (*h, h*_1_, *h*_2_) from [0, 8.0]. *K*_*s*_ was sampled from [0.01, 1.0] instead of [0, 1.0] to avoid division instability when both *K*_*s*_ and the concentration of *S* approaches 0 in the inhibition equation. By contrast, *K*_1_, *K*_2_, and *K*_3_ were sampled from [0, 1.0] since each coefficient contributes only a non-negative additive term to a denominator that is otherwise bounded below by 1.

Each network was simulated from *t* = 0 to *t* = 50, and concentrations of the proteins were recorded at 10 evenly spaced time points. Each simulation solved the ordinary differential equations using the LSODA method, implemented by SciPy’s `solve_ivp`. We set relative and absolute tolerances to 10^*−*2^ and 10^*−*4^, respectively, to reduce the frequency of the ODE solver’s non-convergence, which would have otherwise set the fitness to 10^7^, as stated in 2.2.1, instead of reflecting true lack of oscillatory behavior.

The resulting trajectory was stored as a time series containing the simulated expression level of every gene at each recorded time point. These trajectories were subsequently compared with the specified target behavior during fitness evaluation.

### 2.2. Stochastic Evolutionary Algorithm

#### 2.2.1. Network Initialization

Each evolutionary trial began with 100 randomly generated networks. All parameters initialized were done so using NumPy’s `random` library. The number of genes and edges were randomly generated with regards to the constraints specified in 2.1. For each edge, a regulatory function was randomly selected with equal chance from a list of both single-input and two-input rate laws. Since there were 2 single-input laws and 6 two-input laws, the landscape of rate laws tested consisted of ∼75% gated regulatory equations. A target gene with sufficient input regulator capacity was selected at random, and regulator genes were chosen from the list of genes, excluding the target genes. All regulatory parameters were randomly initialized independently based on the ranges defined in 2.1.

Following the creation of the network, genes that had no incoming or outgoing edges were pruned from the network.

Each trial generated a new initial population, each saved with a random seed. Seeds were recorded alongside the network outputs and configurations to support reproducibility.

##### Fitness and Selection

To measure the accuracy of the model in recreating an oscillator, we implemented a metric for network fitness. Network fitness was evaluated by comparing the simulated trajectory with the target oscillator trajectory. For the objective function, the target alternated between expression levels of 5 and 30 across 10 time points. For each gene, the sum of the squared errors between the simulated and target value at each time point was calculated:

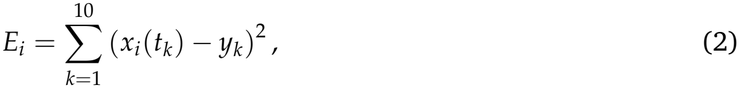

where *x*_*i*_(*t*_*k*_) is the simulated expression level of protein *i* at time *t*_*k*_, and *y*_*k*_ is the target value at time *t*_*k*_. *t*_*k*_ represents the simulation time at time point *k*, where the number of time points is not equivalent to the total simulated time.

The fitness of the network *F* was defined as the smallest error across all of the network’s genes:

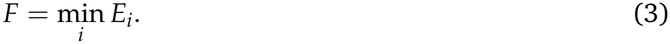

Since minimal deviation from the target expression reflects a lower fitness, lower scores indicated better agreement with an oscillator. When parameters caused network simulations to not converge due to exceeding the tolerances, a fitness of 10^7^ was applied to ensure that the network did not infiltrate future generations. For the experiments in this study, a network was classified as successful when *F ≤* 100. However, an option to set the success fitness score is present in the command-line interface (CLI) tool associated in this paper.

After the initial generation is randomly created, fitness is used to determine the networks that evolve into the next generation. We implement “elitism,” a mechanism where the top *x*% of networks are considered the best and are copied unchanged into the next generation to ensure the preservation of the best networks when faced with mutations in evolution. This percent is configurable in the CLI tool associated, and is set to a default of 10% for this study.

To fill the remaining 90% of the next generation, we implement binary tournament selection. Two “parent” networks were sampled uniformly without replacement from the current population, and the network with lower error was selected to undergo a mutation for the next generation.

Each trial terminated when either a successful network was obtained or the generation limit was reached. A generation entails the creation of 100 networks. The initial, default limit was 500 generations. To increase the success rate of finding oscillators, a one-time extension of 300 generations was applied to each trial that had its fitness score fall below 750 before termination. These parameters are configurable in the CLI tool attached.

#### 2.2.2. Network Evolution

To evolve the network across several generations, it was important to create offspring with sufficient variation so that it could create a fitness-favorable network. To do so, each offspring was created by duplicating a parent network through tournament selection, as detailed in 2.2.1, and applying a single mutation.

The mutation chosen either resampled a regulatory parameter, resampled the degradation rate, changed the rate law, removed a regulatory interaction, or added a regulatory interaction. For randomly sampling a mutation, we assigned a magnitude to each mutation based on the degree of change it introduces to the system. As such, the inverse of these magnitudes were used to compute selection weights. The mutation types were then sampled with probability proportional to the weights, which were normalized across all mutation types allowed. As such, the respective selection weights before normalization were 1/2, 1/4, 1/5, 1/8, 1/6.

Regulatory interaction addition and rate-law mutations preserved the limit of two regulatory inputs per target gene. A rate-law mutation could change a single-input interaction, like an activation or inhibition, into a gated two-input interaction, and vice-versa. As such, there were cases where an extra input was added due to the rate law becoming a two-input law; in these scenarios, we randomly assigned regulatory parameters for the new regulator.

During evolution, the set of permitted two-input rate laws was varied to examine its effect on evolution search. The conditions tested was either enabling all gates; excluding AND, OR, XOR, NOR, or EQ individually; or excluding all two-input logic gates. The restrictions were applied when adding edges and changing rate laws. For the entirety of this experiment, single-input activation and inhibition was available.

After mutating, each offspring was simulated and scored using the fitness function expressed in section 2.2.1. The fitness score of the gene with the lowest score, and thus most similar to the oscillator objective function, was used to represent the score of the entire network. The top 10% most “elite” were chosen for preservation into the next generation, and the cycle repeated until 500 generations, or the set amount of generations in the CLI tool, was reached.

### 2.3. Network Refinement

#### Penalized Fitness Model

Many successful networks that were created followed the correct objective function, but often contained many edges that were not pertinent to the main motif. Therefore, successful networks were subjected to a “refining” evolutionary search that weighted towards networks with lower regulatory interactions and protein counts. For each network, we recalculate the functional error by converting the sum of the squared error, as described in section 2.2.1, to mean squared error to ensure that the refinement model works for varying objective functions. The refinement score combined this error with weighted penalties for the number of regulatory edges and genes as such:

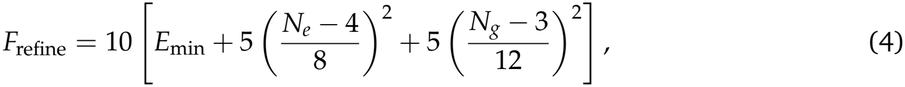

where *E*_min_ is the lowest gene-level mean squared error, and *N*_*e*_ and *N*_*g*_ are the numbers of edges and genes, respectively. Edge and gene counts were scaled using the ranges of 4–12 edges and 3–15 genes used during network initialization. The equal coefficients of 5 gave the two penalties equal weight after scaling; the outer factor of 10 scaled the combined score to match that of the initial sum squared error from the non-refinement evolutionary model.

#### Network Refinement Evolution

Each successful network from the initial search was used as a random seed for the subsequent refinement run. By default, each success network always ran the refinement model for 1 trial. The initial population for each refinement had the original seed and 99 mutated copies of the original, successful seed. Future generations saw the 10% lowest-scoring networks being retained. The remaining 90% of the offspring were generated through tournament selection and mutation similar to that of section 2.2.2. Networks were ranked using the penalized fitness score defined above.

Refinement could resample a regulatory parameter or degradation rate, change a rate law, remove an edge, or add an edge. These operators used selection weights of 1/2, 1/2, 1/3, 1/3, and 1/8, respectively. These were eventually sampled with probability proportional to the weights and normalized across all mutation types allowed. Removing an edge was specifically biased towards having a higher weight compared to that of adding an edge. This bias was intended to remove unnecessary edges, while adding an edge received the lowest weight to ensure that the fitness decreased more often than increased.

Removing edges could leave genes without any regulatory connections. Such genes were removed when the final network was exported through pruning.

The refinement search terminated when the penalized score reached 75 or the generation limit was reached. The initial limit was 300 generations, with a one-time extension of 300 extra generations if the best score fell below 100 to yield a greater success pool. Gene count, edge count, and functional error were recorded before and after refinement to assess changes in structure and target behavior.

### 2.4. Validation

#### Assessing Sustained Oscillators

We evaluated the evolved oscillator networks through stability and extended simulations. Following the approach of Goh et al., we computed a steady state and the respective eigenvalues of the Jacobian matrix of the ordinary differential equation from the Jacobian matrix of the ordinary differential equation calculated in 2.1. The presence of conjugate pairs of complex eigenvalues with a positive real part was evidence of an instability that was indicative of the sinusoidal nature of oscillators. ^6^ The package `Tellurium` was used to compute the Jacobian matrix, the steady state, and the accompanying reduced eigenvalues.

#### Generalization to Other Objective Functions

To evaluate further robustness of the algorithm provided, the evolutionary search was tested beyond oscillatory behaviors. Mainly, the algorithm was implemented on a step-down switch and a short-term dip after a bulk of the analysis pertained to oscillators. Figure 2 illustrates the time-series expression data of the oscillator, step-down switch, and short-term dip objective functions that the evolutionary algorithm was exposed to.

**Figure 2:**
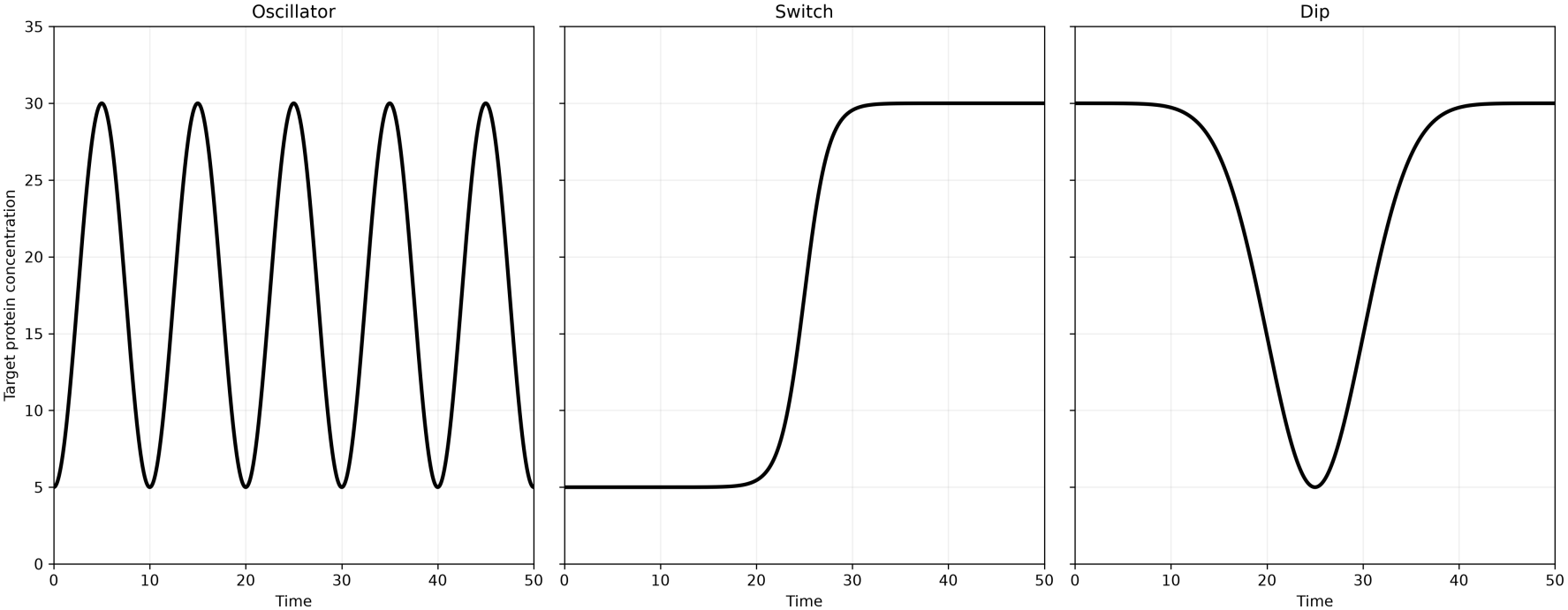
This showcases the plots of the time-series expression data for the oscillator, step-down switch, and short-term dip. The graph showcases the expression of an ideal GRN following the respective objective functions from *t* = 0 to *t* = 50, and follows the expression targets described later on.

**Figure 3:**
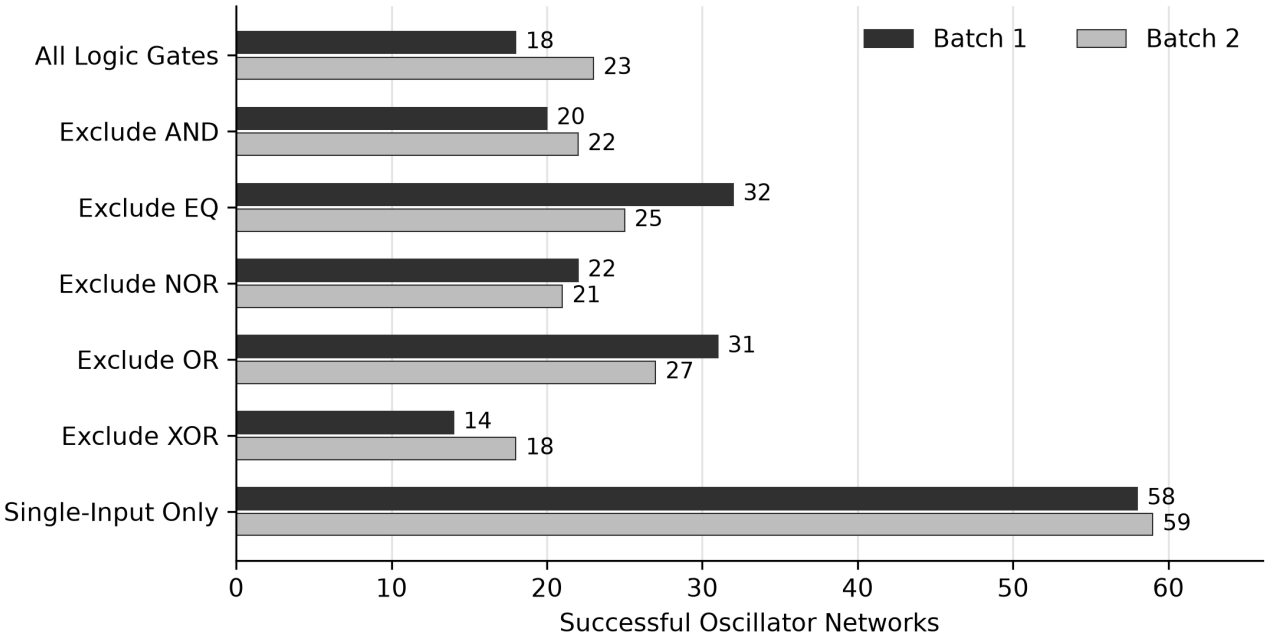
Oscillator successes across both batches, as labeled, in comparison to the removal of certain logic gates. A success is determined based on it reaching a desired fitness. Each condition ran for 100 trials per batch.

**Figure 4:**
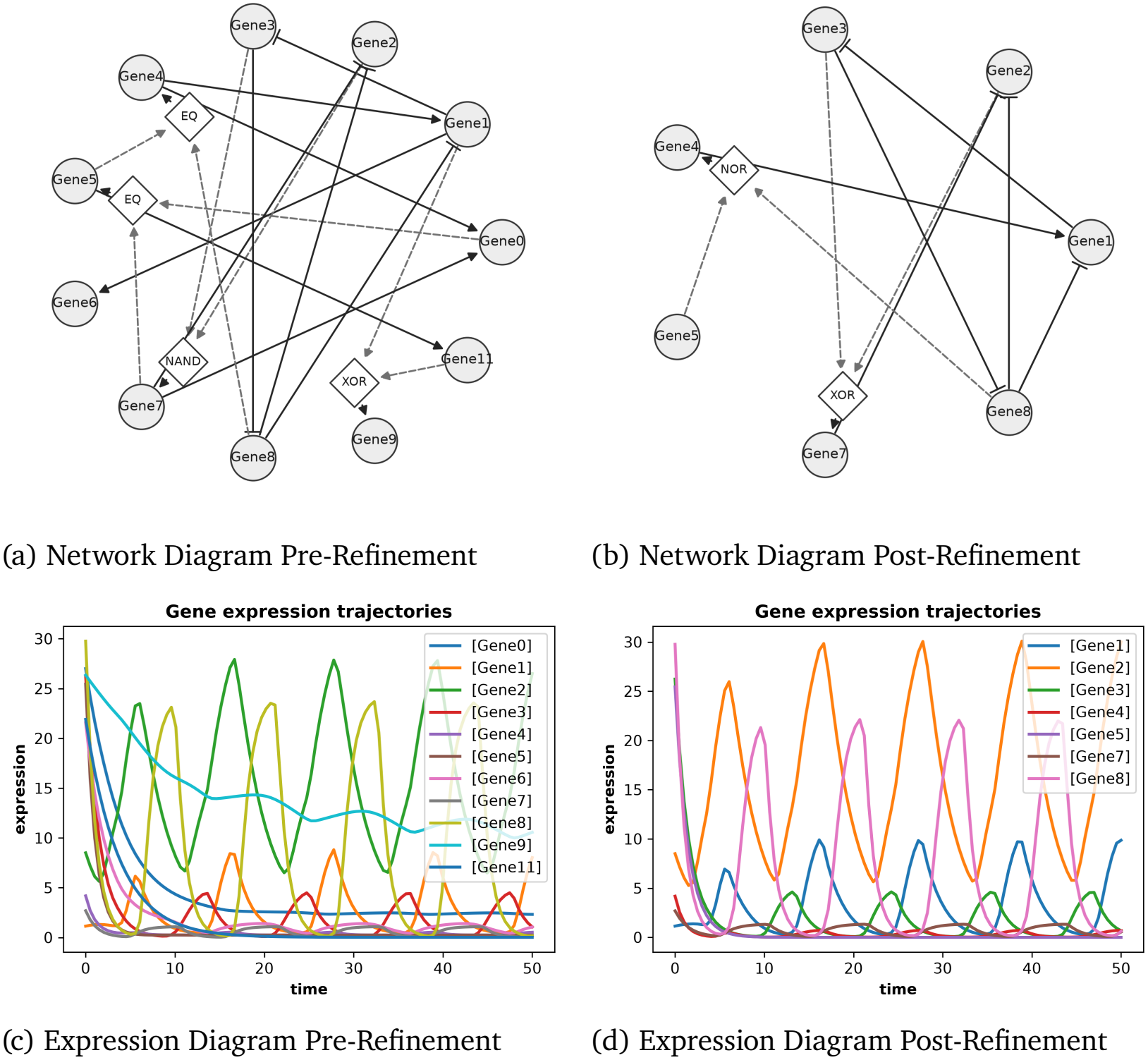
Network and trajectory before and after refinement. Original network in (A), becomes less populated with connections in (B), after refinement. The original trajectory in (C) has mostly oscillations, but Gene 9 is not oscillating. After refinement, all genes are seen oscillating in (D) as a result of unnecessary connections being pruned and fitness becoming lower.

The targets for the step-down switch and short-term dip were represented as the following:

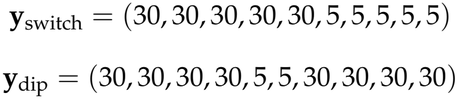

The same network representation, population size, mutation weights, selection methodology, refinement algorithm, and fitness calculations were used for all objective functions. To measure the model’s ability to meet the objective function, both the number of generations taken to achieve the successful network per trial as well as the total number of trials were taken into account.

### 2.5. Computational Performance and Reproducibility

To increase algorithm efficiency, network simulation and fitness evaluation were parallelized using Python’s `multiprocessing` library. At the beginning of each run, a worker pool was created, and the networks being generated were distributed among the workers using `starmap`. By default, the number of workers was set to one fewer than the number of available CPU cores. However, an option to change this number is available as a command-line argument in the CLI. Population construction, selection, mutation, and ranking, however, remained sequential rather than parallelized.

Computational performance was thus evaluated by comparing the same configurations across several different numbers of workers, taking into account the time per generation and total execution time.

For reproducibility, each trial recorded a random seed alongside target trajectory, regulatory functions, convergence status, generations used, elapsed time, final fitness, and fitness history.

The source code, dependency list, default configurations (present in `config.ini`), and example outputs are all available in the accompanying GitHub repository.

## 3. Results

### 3.1. Success Across Different Regulatory Functions

Two batches of oscillatory objective function trials were ran, yielding 390 total successes across 1400 trials. Single-input conditions - which had inhibition or activation - yielded the most successes, with 58/100 in the first and 59/100 in the second, compared to 18/100 and 23/100 when all two-input logic gate laws were available. Therefore, a 58.5% success rate was present for single-input networks, while a 20.5% was present when all rate laws were included.

### 3.2. Refinement Algorithm Reduces Network Size

Of the 390 successful network discussed earlier, 291 of them produced a refined/simplified network that met the penalized fitness criterion. Across those 291 refined networks, the edge count fell from a median of 12 to a median of 8, and the gene count fell by 1.

4 shows an example of an oscillator from a run where no logic gates were restricted. In this, all genes appear to showcase oscillatory patterns, except for Gene 9, which gets removed through refinement. The figure evidently shows a more present oscillatory behavior and fewer connections in the network.

### 3.3. Analyzing Oscillator Validation

The Jacobian analysis to figure out whether the networks had sustained oscillators were tested on 390 models. Of them, 150 presented a result; the other 240 models failed to produce either a steady-state or failed in the calculations around the Jacobian and eigenvalues. Of the 150 networks, 138 networks appeared to have both a positive real part of an eigenvalue and a conjugate pair, signifying that the algorithm created in this research created sustained oscillators a majority of the time.

During network generation in the evolutionary algorithm, the time frame in which the network was simulated was confined in order to parse through networks efficiently. Here, we extended the simulation of one of the networks that the Jacobian analysis flagged as being sustained, and likewise, the periodic nature of the oscillator appears to persist. Figure 5 demonstrates this.

**Figure 5:**
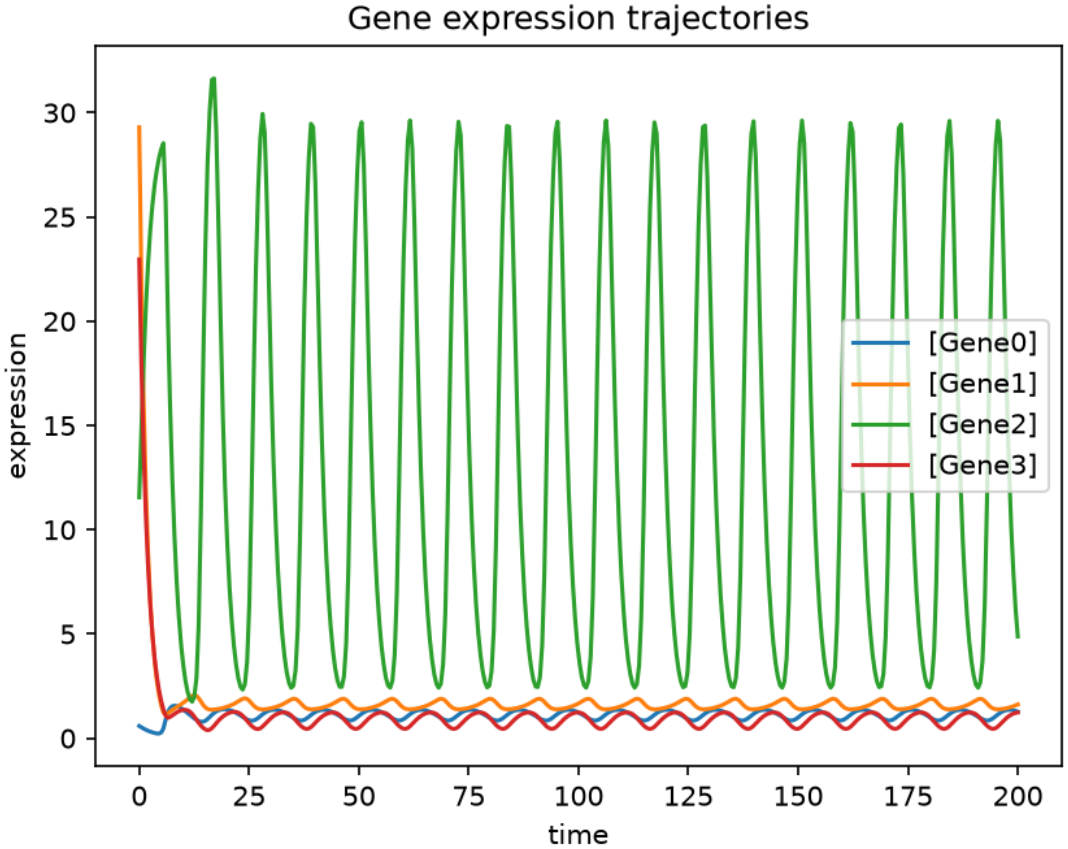
During original network generation, the networks were simulated from *t* = 10 to *t* = 50. Here, we used a network that the Jacobian analysis proved to be sustained and extended the simulation to *t* = 200, providing a visual counterpart to the analysis. As seen, this oscillator (generated from the experiment ran with all logic gates) continues to have oscillations with the same amplitude for Genes 0, 1, 2 and 3, verifying the results of the Jacobian analysis.

**Figure 6:**
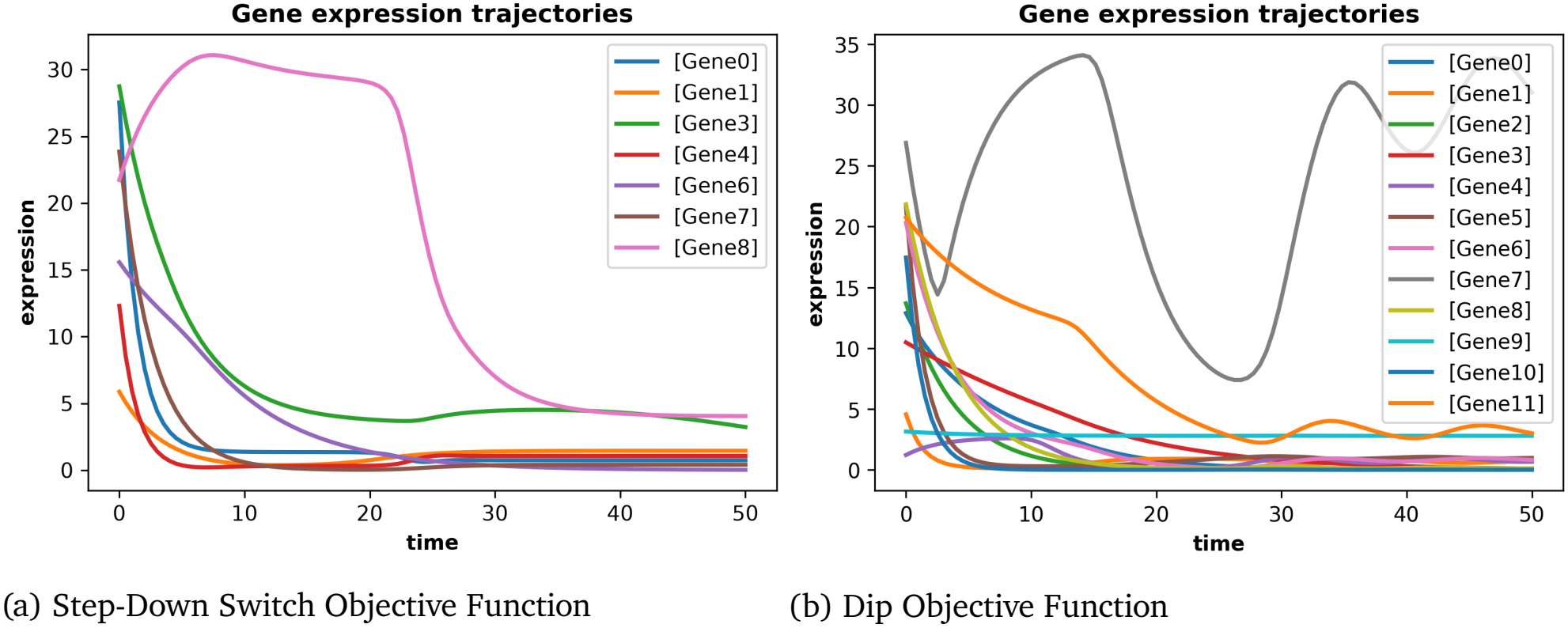
In (a), a step-down trajectory, an example from analysis, is seen, where Gene 8 embodies the objective function. In (b), Gene 7 showcases the dip objective function in an example from analysis.

**Figure 7:**
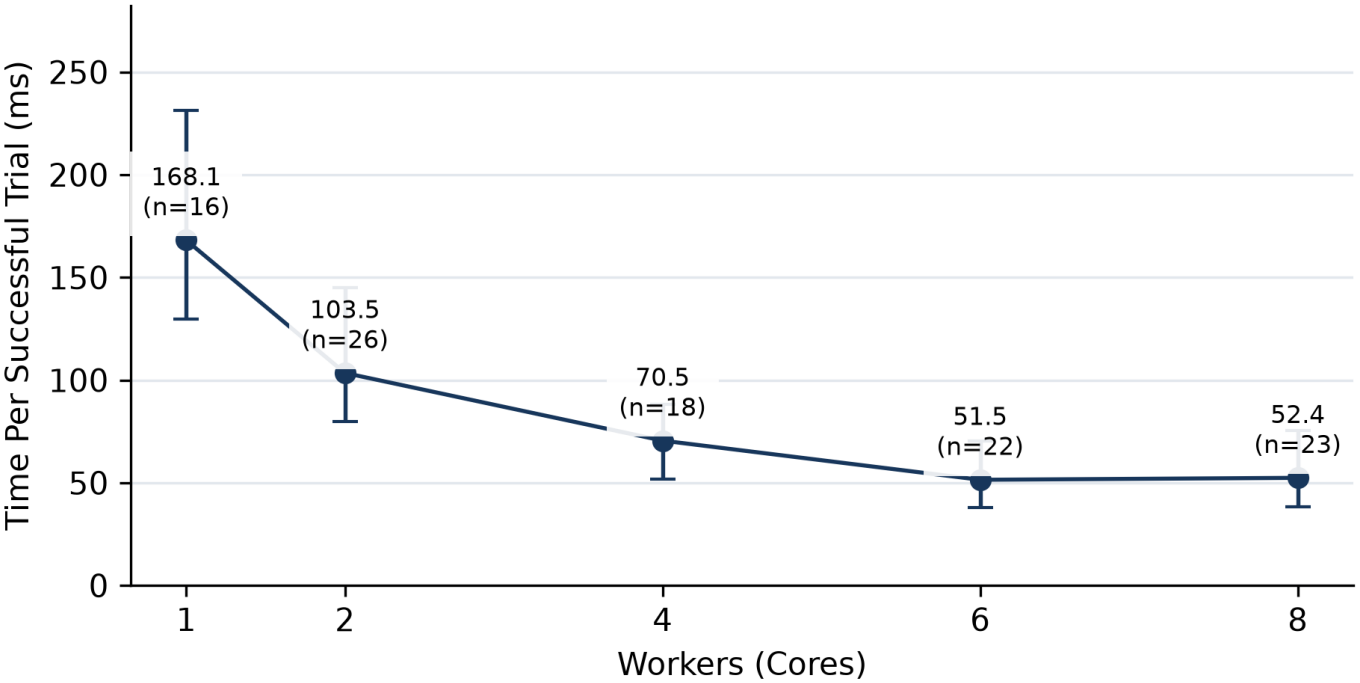
When testing the worker cores of 1, 2, 4, 6, and 8 across 100 trials, the time per trial decreased as the cores increased up till 6 cores. It changed from 168.1 ms with one worker to 103,5, 70.5, 51.5, and 52.4 ms with two, four, six, and eight workers, respectively

### 3.4. Successful Generalization Beyond Oscillators

To test beyond oscillators, the evolutionary algorithm was tested on a step-down switch and a dip, as per 2.4. Of the 60 trials ran for the dip objective functions, 9 produced successful networks. A similar rate was seen when running the step-down switch. These outcomes establish that the search can find matches for various trajectories, albeit at a slower rate. 6a and 6b showcase the saved models with the lowest fitness for the step-down and dip functions respectively.

### 3.5. CPU Worker Count and Search Time

100 runs were ran for all gates by cycling the number of workers from 1, 2, 4, 6, and 8. The median time per generation decreased as workers increased, from 168.1 ms to 103,5, 70.5, 51.5, and 52.4 ms with two, four, six, and eight workers, respectively. 7 showcases this trend. The medians for six-workers and eight-workers were similar. These estimates describe the successful searches observed in each worker setting, not the comparison of the recreation of specific networks of specific seeds.

## 4. Discussion

This research showcased how the available regulatory functions influenced how often evolutionary search found a network that would create oscillating gene expression values. In both batches of testing, the single-input activation and inhibition yielded most oscillators. Further experimentation on the universality of this trend on other objective functions would be needed to determine the main regulatory drivers of oscillatory behaviors.

Additionally, the refinement algorithm returned smaller, more understandable networks for most of the successful networks and reduced fitness even more when compared with the initial network. the penalization function in the refinement algorithm penalizes any deviations from the target as well as larger numbers of edge and gene counts. These mechanisms therefore act together in refinement, while allowing for a large array of networks to be found during the initial search.

Original search for the networks measured fitness on a short interval, meaning that the network could be a temporary oscillator. This was solved through the Jacobian analysis, where the steady state equilibrium was used to find the eigenvalues. 138 of the 150 checks had a positive real part and conjugate eigenvalue, validating the oscillating nature of 92% of such networks.

Testing different numbers of CPU cores used, as a result of the `multiprocessing` embedded in the algorithm, reduced time per generation was seen.

The step-down switch and dip objective functions demonstrate the applicability of the algorithm to functions beyond oscillators. Being able to derive GRNs for time-series expression data from laboratory experiments would estimate the robustness of the algorithm beyond these objective functions.

Overall, this research uses evolutionary networks to curate GRNs that follows a fitness function, of which there could be several different solutions. After the successful nature of this framework on certain objective functions, the next steps for this framework would be the application on biological, time-series gene expression data. Within the present scope, the results presented establish an approach for generating and refining GRNs with a scope beyond artificial objective functions.

## 5. Code and Data Availability

The evolutionary search and refinement algorithm implementations are found in `src/` folder in the GitHub repository associated. Code for the creation of each figure and the code for each experiment is likewise in the repository.

## ACKNOWLEDGMENTS

This work was supported by NIH Biomedical Imaging and Bioengineering award P41 EB023912 at the Center for Reproducible Biomedical Modeling (https://reproduciblebiomodels.org/).

The content is solely the responsibility of the authors and does not necessarily represent the official views of the National Institutes of Health, or the University of Washington.

